# Development of a YOLO-Based Automated Analysis System for DNA Fiber Assays and Its Implementation as a Web Application

**DOI:** 10.64898/2026.12.01.770679

**Authors:** Takuma Yamato, Hiroki Karasawa, Ryotaro Kawasumi, Kouji Hirota, Kiyoshi Nishikawa, Kan Okubo, Takuya Abe

## Abstract

Measurement systems for DNA replication velocity are essential assays for elucidating the mechanisms of DNA replication and characterizing various compounds that act on DNA. Among these, the DNA fiber assay is widely utilized as an effective method for directly evaluating DNA replication rates by visualizing nascent DNA strands. However, acquired fluorescence microscopy images frequently contain background noise, uneven staining, and overlapping fibers, making accurate automated extraction and length measurement of DNA fibers difficult using simple rule-based image analysis algorithms. Consequently, most analyses still rely on manual measurements by researchers, which is labor-intensive and limits reproducibility.

Although several machine learning-based automated DNA fiber analysis methods have been proposed in recent years, their training datasets are not publicly available, and they are rarely implemented in user-friendly formats accessible to bench scientists. Furthermore, rapid advancements in computer vision, particularly object detection models, offer the potential to achieve higher accuracy than existing tools. In this study, we developed a novel automated DNA fiber analysis system based on the object detection model YOLOv8 (You Only Look Once v8). To improve annotation quality, we introduced automated segmentation using the Segment Anything Model (SAM) into the training data generation pipeline. Additionally, we applied an AI-based super-resolution technique as an auxiliary preprocessing step for low-resolution microscopy images and evaluated its contribution to analytical accuracy. Beyond ongoing replication tracks, our system enables the automated detection and classification of DNA fibers representing replication initiation and termination stages. Experimental results across datasets acquired under multiple imaging conditions demonstrated that our method achieves superior detection performance compared to conventional approaches and maintains stable analytical accuracy even on datasets acquired under conditions absent from the training set. Because the developed system is implemented as a web application, its generalization performance is expected to further improve through continuous updates incorporating images acquired across diverse laboratory environments.

## Introduction

To divide and proliferate, cells must accurately replicate their genetic information encoded in DNA. In mammalian cells, DNA replication proceeds at a high speed of approximately 50 nucleotides per second via DNA polymerases; however, the progression rate of replication forks fluctuates due to multiple factors, including deficiencies in replication machinery components, template DNA damage, and depletion of deoxyribonucleoside triphosphates (dNTPs)^1,2^. Therefore, quantitatively evaluating DNA replication velocity is a critical experimental approach for understanding the molecular mechanisms governing cell cycle regulation, genome stability, and associated human diseases.

The DNA fiber assay is a technique that enables direct assessment of replication fork progression by sequentially incorporating nucleoside analogs into nascent DNA strands and visualizing individual DNA molecules as linear structures^3^. In this assay, two distinct labels generate Red (R) and Green (G) tracks, allowing inference of replication elongation, initiation, and termination based on track lengths and spatial arrangements. However, fluorescence microscopy images obtained via this method often suffer from background noise, uneven staining, overlapping fibers, and ambiguous color boundaries, posing technical challenges for accurate fiber extraction and analysis^4,5^.

Currently, image analysis in DNA fiber assays relies heavily on manual measurements performed by researchers. This approach not only incurs substantial time and labor costs but also introduces potential bias due to subjective judgment. Thus, there is a strong demand for automated analytical methods that ensure objectivity and reproducibility. To address this challenge, convolutional neural network (CNN)-based automated DNA fiber analysis tools, such as FiberAI, qAID, and DNAi, have been reported^6–8^. Among them, FiberAI, introduced as a pioneer in 2020, estimates fiber lengths from segmentation outputs and was reported to achieve an average precision (AP) of approximately 90% in fiber detection. However, the training dataset for FiberAI is not publicly available, and its applicability to images acquired under different experimental conditions remains unclear^6^. Meanwhile, DNAi, reported in 2026, achieved a Pearson correlation coefficient (*r*) of 0.95 and a Spearman rank correlation coefficient (*ρ*) of 0.94—albeit under different evaluation metrics—demonstrating quantitative results closely matching manual human analysis^8^. Nevertheless, deploying DNAi requires considerable programming familiarity, including configuring a local Python execution environment and resolving package dependencies, or managing notebook operations and tunneling configurations on Google Colab. Furthermore, local CPU environments suffer from limited processing speed, whereas cloud-based execution environments raise persistent concerns regarding session disconnections and data security when uploading unpublished experimental images to external third-party servers.

To achieve both high detection accuracy and practical usability in wet-lab settings, we constructed a novel automated DNA fiber analysis system based on the object detection model YOLOv8^9^ and implemented it as a fully web-based application backed by a dedicated GPU compute server hosted on a custom domain. Equipped with advanced feature extraction and instance segmentation capabilities, YOLOv8 enables stable detection of elongated and structurally complex DNA fibers. To further improve accuracy and versatility, we introduced the following technical refinements: first, to enhance robustness, we fine-tuned YOLOv8 using DNA fiber images acquired under multiple experimental conditions; second, to accurately learn individual fiber morphologies, we incorporated automated segmentation using the Segment Anything Model (SAM) ^10^; and third, as an auxiliary approach to improve detection performance on low-resolution microscopy images, we integrated an AI-based super-resolution technique^11^. As a result, our model achieved a segmentation mean average precision (Mask mAP) of 70.16% in accuracy evaluations and yielded quantitative results closely matching manual human analysis.

In addition, our system allows users to simply access the dedicated website via a standard web browser and drag-and-drop microscopy images to immediately execute the entire pipeline—from GPU-accelerated inference to quantitative analysis—on the dedicated server. By completely eliminating the need for local environment setup or command-line operations, the system enables wet-lab researchers to perform intuitive and rapid analyses as part of their daily experimental routines.

## Materials and Methods

### Dataset Description

To evaluate the performance and generalizability of the proposed framework, we utilized DNA fiber images previously acquired under diverse experimental conditions at the Laboratory of Biochemistry, Tokyo Metropolitan University. Images were captured using a BZ-X810 fluorescence microscope (Keyence, Tokyo, Japan). DNA fiber staining was performed according to the previously described method^12^. These datasets represent a broad range of experimental conditions, with variations in fiber length, staining intensity, background noise, fiber density, and degree of overlap (Table 1). Across all datasets, fibers were annotated into classes representing replication initiation (GRG), elongation (RG/GR), and termination (RGR) (Figure 1 and Table 1).

- **Dataset 1:** Used for model training and evaluation, consisting of 550 images acquired under various experimental conditions. It includes variations in fiber morphology, staining contrast, and image quality resulting from differences in sample preparation and microscope parameters. This dataset was used for training, validation, and testing of detection models.
- **Dataset 2:** Used to verify whether the model can capture changes in replication velocity under replication stress conditions. It comprises 61 images acquired with the same microscope and camera as Dataset 1, derived from cells treated with the DNA synthesis inhibitor cytarabine (Ara-C) at concentrations of 0, 100, 300, and 1,000 nM. Manual analysis in this study showed that Ara-C decreases replication velocity in a concentration-dependent manner. This dataset was used to test whether our model could reproduce these manual results.
- **Dataset 3:** Used to validate performance on fiber images captured under different imaging environments (e.g., different microscopes and cameras). It consists of 105 images obtained from the human prostate cancer cell line DU145^13^, including samples treated with the topoisomerase 1 inhibitor camptothecin (CPT) to reduce DNA replication velocity, as well as samples co-treated with an ATR inhibitor to rescue CPT-induced replication slowdown.

**Figure 1.**
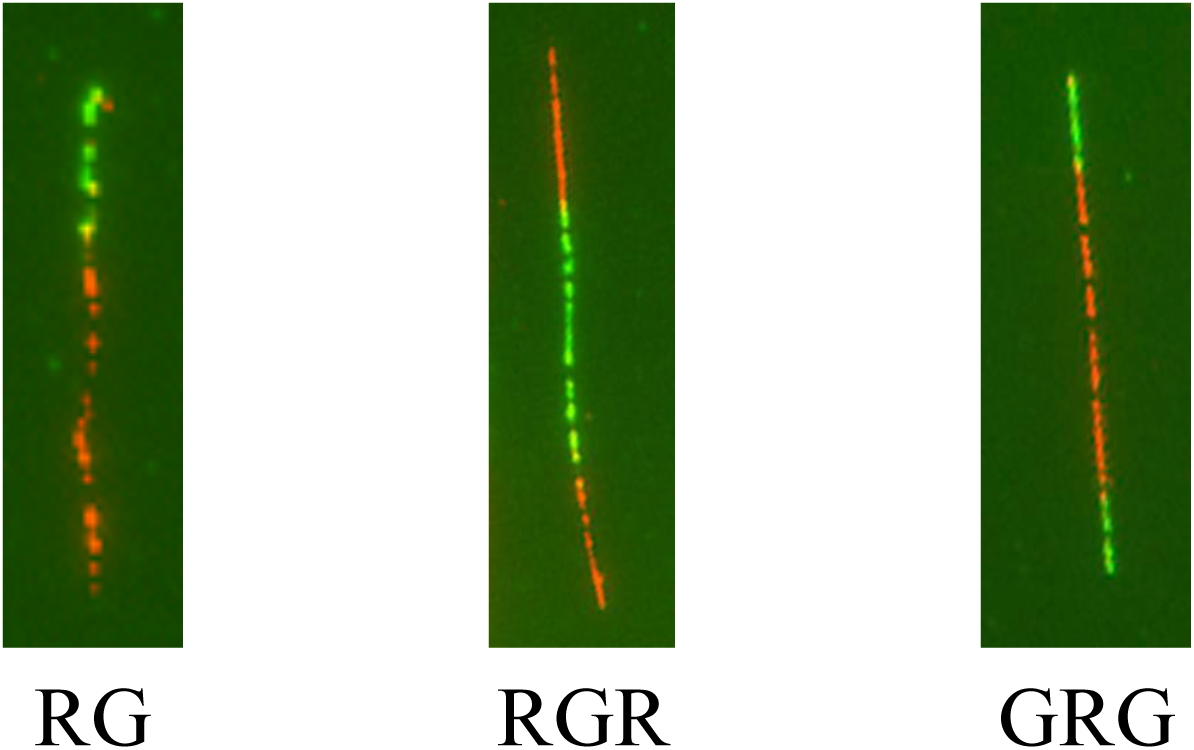
Representative DNA fiber staining patterns. RG: ongoing replication (elongation); GRG: replication initiation; RGR: replication termination.

**Table 1.** Number of annotated DNA fiber samples in each dataset.

|  |  | **Total** | **RG** | **RGR** | **GRG** |
|---|---|---|---|---|---|
| **Dataset1** | **Training** | 4991 | 4431 | 220 | 340 |
|  | **Validation** | 642 | 567 | 26 | 49 |
|  | **Test** | 677 | 601 | 30 | 46 |
| **Dataset2** | **Test** | 392 | 301 | 39 | 52 |
| **Dataset3** | **Test** | 1011 | 855 | 18 | 138 |

### Overview of the System

The DNA fiber analysis framework is designed to perform automated detection, structural classification, and quantitative measurement of DNA fibers from fluorescence microscopy images within a single unified pipeline. The overall system comprises three primary stages: (1) image preprocessing, (2) instance segmentation-based detection and classification, and (3) quantitative fiber length analysis (Figure 2).

**Figure 2.**
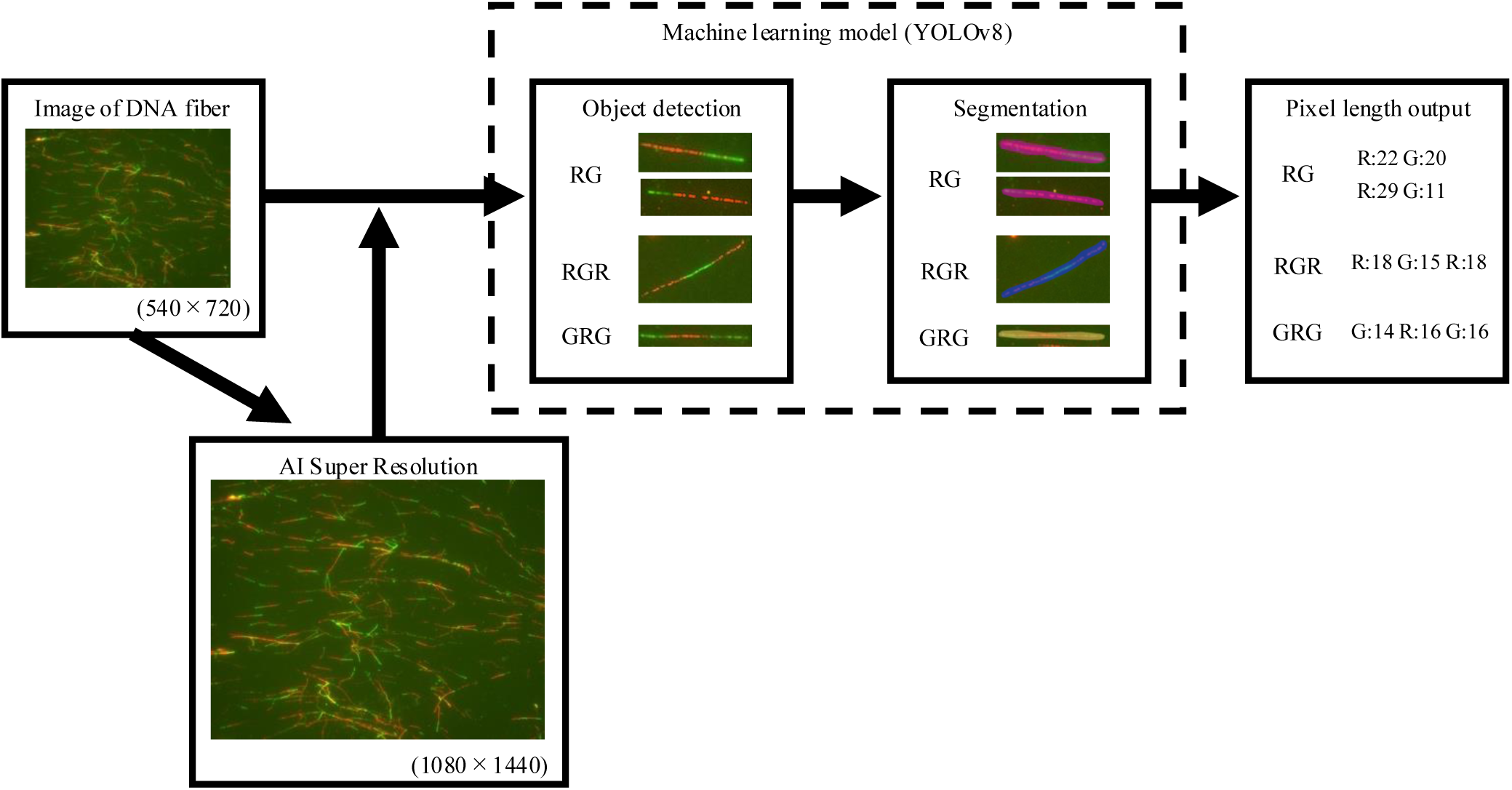
Schematic overview of the proposed analysis system. Input DNA fiber images meeting or exceeding the threshold resolution are directly analyzed by the YOLOv8-based object detection model, whereas images below the threshold undergo Real-ESRGAN super-resolution preprocessing prior to detection. Individual fiber lengths are automatically calculated from the segmentation masks generated by the detection model.

First, input images undergo preprocessing to standardize spatial resolution and enhance feature visibility. Because the YOLOv8 model is trained with a fixed input dimension, all images are resized to a uniform resolution. For images with insufficient spatial resolution, an optional AI-based super-resolution method is applied prior to resizing to enhance fiber continuity and clarify color boundaries between labeled segments.

Second, the preprocessed images are fed into the YOLOv8-based instance segmentation model. The model detects individual DNA fibers as distinct instances while simultaneously performing pixel-level segmentation. Furthermore, a multi-class classification scheme is integrated to distinguish fiber patterns corresponding to different replication states—namely elongation, termination, and initiation. This enables simultaneous localization, segmentation, and structural classification within a single inference pass.

Finally, quantitative analysis of DNA fibers is conducted based on the segmentation outputs. For each detected fiber, the corresponding segmentation mask is extracted and processed to obtain a 1-pixel-wide centerline representation. Color information along the centerline is then analyzed to classify each segment as Red (R) or Green (G), and individual segment lengths as well as total fiber lengths are calculated in pixels. These measurements serve as quantitative metrics for determining DNA replication rates.

By integrating preprocessing, detection, classification, and measurement into a single framework, the proposed system enables robust and consistent analysis of DNA fiber images across diverse experimental conditions.

### Training Data Preparation Using SAM

To construct high-quality training data for DNA fiber detection and segmentation, we adopted a semi-automated annotation strategy based on SAM^10^. Manual annotation of DNA fiber images using tools such as LabelMe^14^ is labor-intensive. Furthermore, accurately tracing fiber contours is challenging because of their thin and often indistinct boundaries. Therefore, we utilized SAM to generate zero-shot candidate segmentation masks from input fluorescence microscopy images. Upon receiving an image, SAM produces candidate masks corresponding to various object-like regions, including both genuine DNA fibers and irrelevant structures such as background artifacts and noise.

From these candidate masks, regions corresponding to valid DNA fibers were manually selected based on morphological features and staining patterns. Specifically, isolated linear structures were retained, whereas fibers overlapping with other fibers or exhibiting non-linear morphologies were excluded from analysis. The selected masks were then assigned to one of three structural classes—elongation (RG), termination (RGR), or initiation (GRG)—according to the spatial arrangement of their colored segments.

The final annotations consist of instance-level segmentation masks, corresponding bounding boxes, and class labels for each DNA fiber, which were converted into the format required for training the YOLOv8-based instance segmentation model.

### Model Training

In this study, we adopted YOLOv8 as the base object detection architecture for DNA fiber detection and segmentation, owing to its well-established stability in forward/inverse transformations across diverse computing environments and its mature inference ecosystem^9^. A model pre-trained on general object detection tasks was used for initial weights and subsequently fine-tuned to adapt to DNA fiber images.

A subset of Dataset 1 (comprising 4,991 fibers in total) was used for training, with each DNA fiber annotated with both a bounding box and an instance segmentation mask as ground truth. Training was performed using an input image size of 1,440 × 1,440 pixels. All layers of the model were fine-tuned to adequately capture morphological features specific to DNA fiber structures. Fibers were categorized into three classes (RG, RGR, and GRG) based on their replication states, and the model was trained to detect and classify these structures simultaneously.

To ensure robust evaluation, the training, validation, and testing cycle was repeated five times, and the average performance scores across the five trials were used for subsequent analyses.

### Preprocessing for Low-Resolution Images

To improve detection performance on low-resolution DNA fiber images, we incorporated an AI-based super-resolution preprocessing step into the proposed framework. Due to variations in microscopy settings and acquisition resolutions, test images may have lower spatial resolution than the training dataset, resulting in blurred fiber continuity and indistinct color boundaries. These factors can adversely affect both segmentation accuracy and downstream quantitative measurements.

To address this issue, we employed Real-ESRGAN, a generative adversarial network (GAN)-based super-resolution model, to enhance the spatial resolution of input images^11^. Real-ESRGAN utilizes a deep convolutional architecture equipped with Residual-in-Residual Dense Blocks (RRDB) to reconstruct high-frequency details and restore fine structural features from low-resolution inputs. In this study, a pre-trained Real-ESRGAN model was used without additional fine-tuning.

Super-resolution preprocessing was applied conditionally based on input image resolution. Specifically, when the dimensions of an input image were smaller than the target resolution required by the YOLOv8 model (1,440 × 1,440 pixels), super-resolution was first applied to upscale the image while preserving structural details, followed by resizing to the target resolution. Conversely, images that already met or exceeded the target resolution underwent standard resizing only, avoiding unnecessary interpolation artifacts. Figure 3 shows a representative example of super-resolution preprocessing; compared to the original low-resolution image, the enhanced image exhibits improved fiber continuity and sharper boundaries between Red and Green segments.

**Figure 3.**
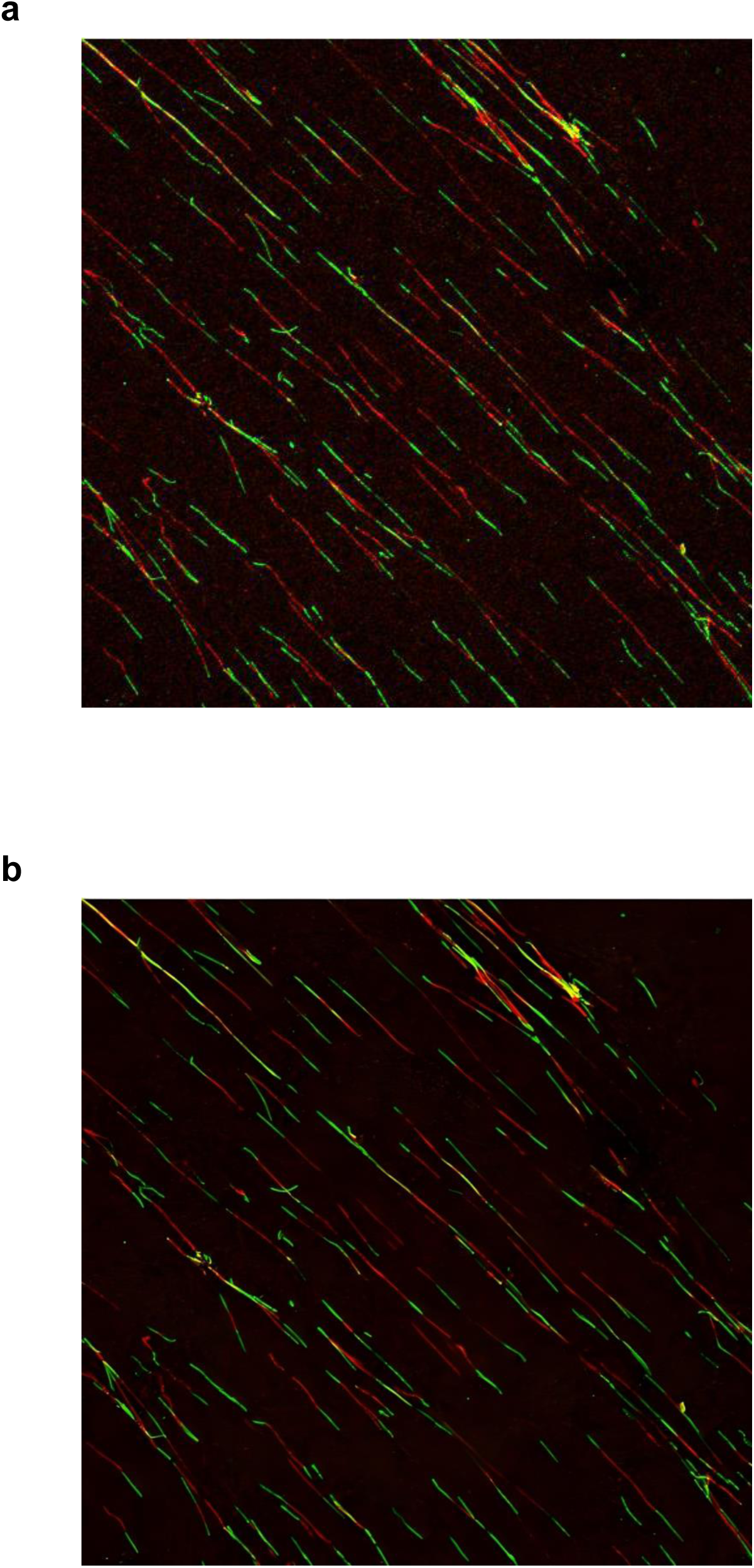
Comparison of fluorescence microscopy images before and after Real-ESRGAN super-resolution processing. (a) Original low-resolution image (512 × 512 pixels); (b, bottom) super-resolved image (1,440 × 1,440 pixels).

### Fiber Length Calculation Algorithm

We developed an algorithm to calculate DNA fiber lengths in pixels using the instance segmentation outputs generated by YOLOv8. While the foundational processing pipeline follows that of the conventional FiberAI algorithm^6^, our implementation differs in that segmentation masks are derived from YOLOv8. First, the mask region corresponding to each target fiber is extracted from the YOLOv8 instance segmentation output. Next, binarization is applied to clearly separate the foreground fiber region from the background. Morphological operations are then performed to remove noise and correct small discontinuous regions, yielding a refined binary mask.

Subsequently, skeletonization (thinning) is applied to the preprocessed binary mask to extract the centerline of the DNA fiber as a 1-pixel-wide linear structure. This centerline preserves the curved geometry of extended fibers while reducing the representation to the minimal structural information required for length measurement.

Once the centerline is extracted, the RGB values at the corresponding coordinates in the original image are referenced to classify each centerline pixel into Red (R) or Green (G) segments based on staining intensity. Color assignment is determined using the relative luminance relationship between the R and G channels at each pixel, combined with local neighborhood smoothing to suppress the effects of uneven staining and color boundary fluctuations. Finally, the color-classified centerline pixels are summed for each channel to determine the pixel lengths of the Red and Green segments, and their sum is defined as the total DNA fiber length. This pipeline consistently yields length measurements linked to structural classifications for every detected fiber within a unified framework.

### Implementation as a Web Application

To enable life science researchers to use the developed analysis system without requiring programming expertise or specialized computational knowledge, we implemented it as a web application (Figure 6a). Users can obtain DNA fiber detection, structural classification, and quantitative length results simply by uploading microscopy images via a web browser. All computational environments required for execution are centralized on the server side, eliminating the need for users to install dependency libraries or configure local GPU hardware. Furthermore, packaging the runtime environment as fixed container images ensures consistent, platform-independent analytical results.

The application architecture consists of two servers: a web server that handles user requests and an API server that executes the analytical pipeline. We deployed nginx as the web server to serve static files to the browser and act as a reverse proxy forwarding analysis requests to the API server. The API server operates on a GPU-equipped machine and runs a Python-based Flask REST API served via Gunicorn (WSGI server). The trained YOLOv8 model is loaded into GPU memory once upon server startup and reused across subsequent inference requests. All server components are containerized using Docker and managed via configuration files.

Prior to analysis, users specify two parameters: the detection confidence threshold and the physical scale per pixel (µm/pixel), which govern fiber filtering and conversion from pixel counts to physical lengths. Up to 20 images can be uploaded simultaneously via drag-and-drop or file selection, and the server processes each image sequentially. The backend executes the exact pipeline described in the “Fiber Length Calculation Algorithm” section: YOLOv8 instance segmentation, mask binarization and morphological denoising, centerline skeletonization, centerline pixel color classification, and segment-wise pixel summation.

For each detected DNA fiber, the system outputs an identification number, structural class (RG, RGR, or GRG), detection confidence score, Red and Green segment pixel counts, total pixel count, and physical fiber length calculated using the user-defined scale. Note that the detection confidence score reflects YOLOv8’s classification certainty for the assigned structural class rather than the precision of length measurement. In addition, the interface displays the full image overlaid with detection results alongside cropped bounding-box thumbnails of individual fibers. Identification numbers overlaid on the full image correspond directly to the individual thumbnails, allowing users to verify the spatial origin of each detected fiber. All measurement results can be batch-downloaded as a single Excel file. For data privacy and resource management, uploaded images and analytical outputs are not retained on the server and are discarded immediately after each request.

## Results

### Evaluation of Detection Performance

FiberAI, introduced in 2020 as a pioneer in AI-based DNA fiber analysis, employs a Mask R-CNN-based object detection model trained on 684 fibers across 180 images and was reported to achieve a mean average precision (mAP) exceeding 0.90 on the authors’ test dataset^6^. First, we evaluated FiberAI on the test split of Dataset 1 using mAP metrics. To assess localization accuracy and pixel-level segmentation quality separately, we calculated both bounding-box mAP (Box mAP) and segmentation mask mAP (Mask mAP). FiberAI yielded a Box mAP@0.5 of 0.1903 and a Mask mAP@0.5 of 0.1817, demonstrating insufficient fiber detection (Table 2). These scores are markedly lower than those reported in the original study (Box mAP@0.5 of 0.91 and Mask mAP@0.5 of 0.90), likely due to substantial differences in image characteristics between FiberAI’s training set and Dataset 1. Thus, while FiberAI performs accurately on images acquired under identical conditions, it lacks sufficient generalizability across different experimental setups.

**Table 2.**
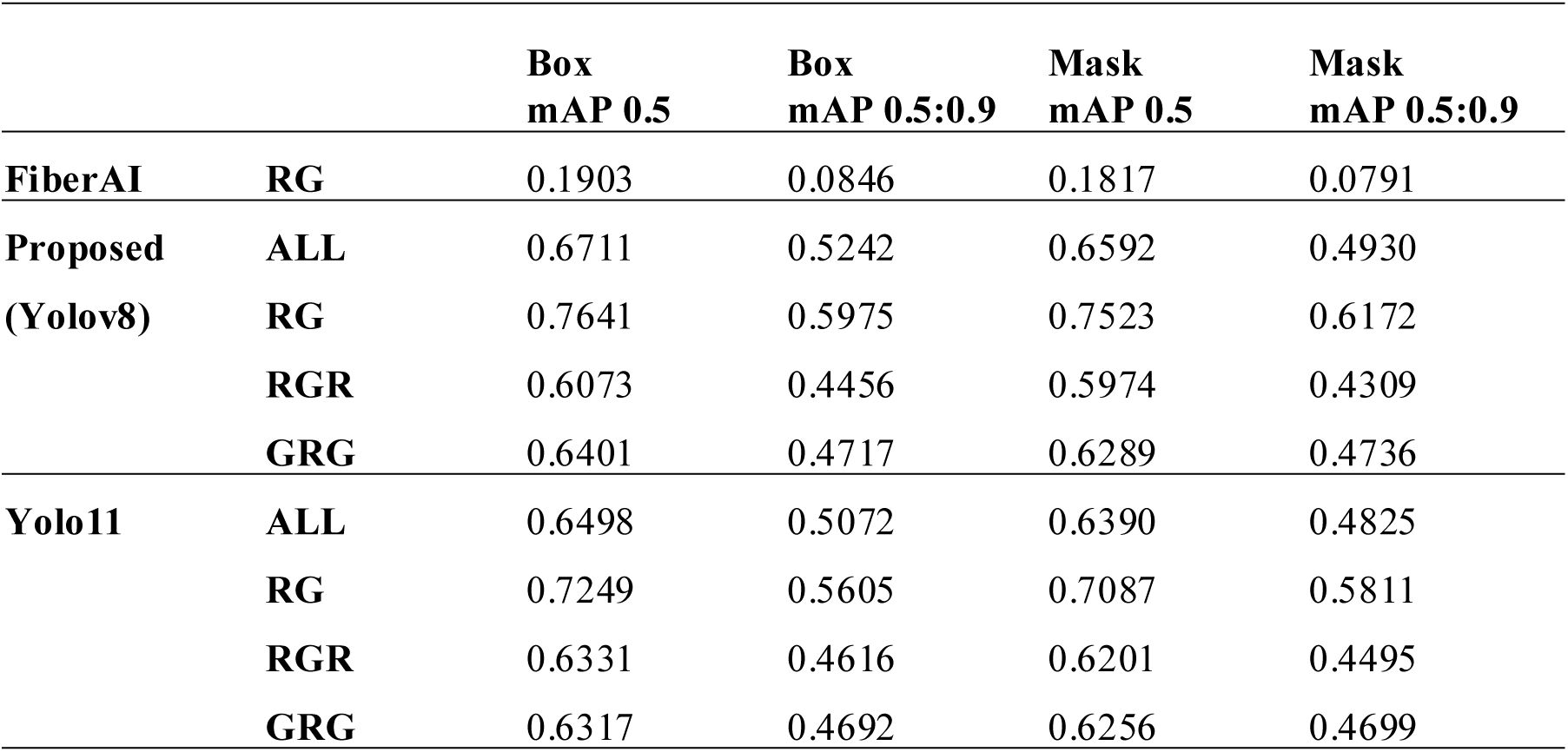
Detection and segmentation accuracy on the test split of Dataset 1.

Next, we evaluated our proposed YOLOv8-based method on Dataset 1. Although a direct comparison with FiberAI is nuanced because our training data were acquired under conditions identical or similar to the test set, our YOLOv8-based model achieved solid accuracy for elongation fibers (RG), with a Box mAP@0.5 of 0.7641 and a Mask mAP@0.5 of 0.7523 (Table 2). Moreover, unlike FiberAI, our system detects termination (RGR) and initiation (GRG) structures in addition to simple elongation tracks, achieving an overall Box mAP@0.5 of 0.6711 and Mask mAP@0.5 of 0.6592 across all classes. The lower overall mAP@0.5 compared to the RG-only score is attributable to the substantially smaller proportion of RGR and GRG instances in the training set, which lowered detection precision for these minor classes.

Because newer versions of YOLO up to YOLO12 have since been released, we also trained a model based on the widely adopted YOLO11 architecture^15^ using Dataset 1. Unexpectedly, YOLO11 yielded a Box mAP@0.5 of 0.6498 and a Mask mAP@0.5 of 0.6390, showing no improvement over YOLOv8 (Table 2). Consequently, we selected the more stable YOLOv8-based model for all subsequent experiments.

### Validation of Correlation with Manual Analysis

We next examined whether our model could reproduce manual measurements in samples where DNA replication velocity was pharmacologically modulated, using Dataset 2 as the test set. In this dataset, cells were co-treated with IdU and varying concentrations of Ara-C, a nucleoside analog that inhibits DNA polymerase. Ara-C treatment shortens Green tracks, thereby increasing the Red/Green (R/G) ratio. Manual analysis demonstrated a concentration-dependent decrease in replication velocity induced by Ara-C.

When the same images were analyzed using AI models, FiberAI failed to reproduce the concentration-dependent trend observed manually, whereas our YOLOv8-based model largely recapitulated the dose-dependent reduction in replication velocity (Figure 4). Furthermore, the model achieved a Box mAP@0.5 of 0.6592 and a Mask mAP@0.5 of 0.6558 on Dataset 2, comparable to its performance on Dataset 1 (Table 3). However, an inversion was observed between the 300 nM and 1,000 nM treatment groups in the YOLOv8-based analysis. This discrepancy is likely because fibers with extremely high R/G ratios—where the Green segment is reduced to a punctate dot—were under-detected by the model. Therefore, users should account for the reduced detection sensitivity for such extreme punctate fibers when applying this model.

**Figure 4.**
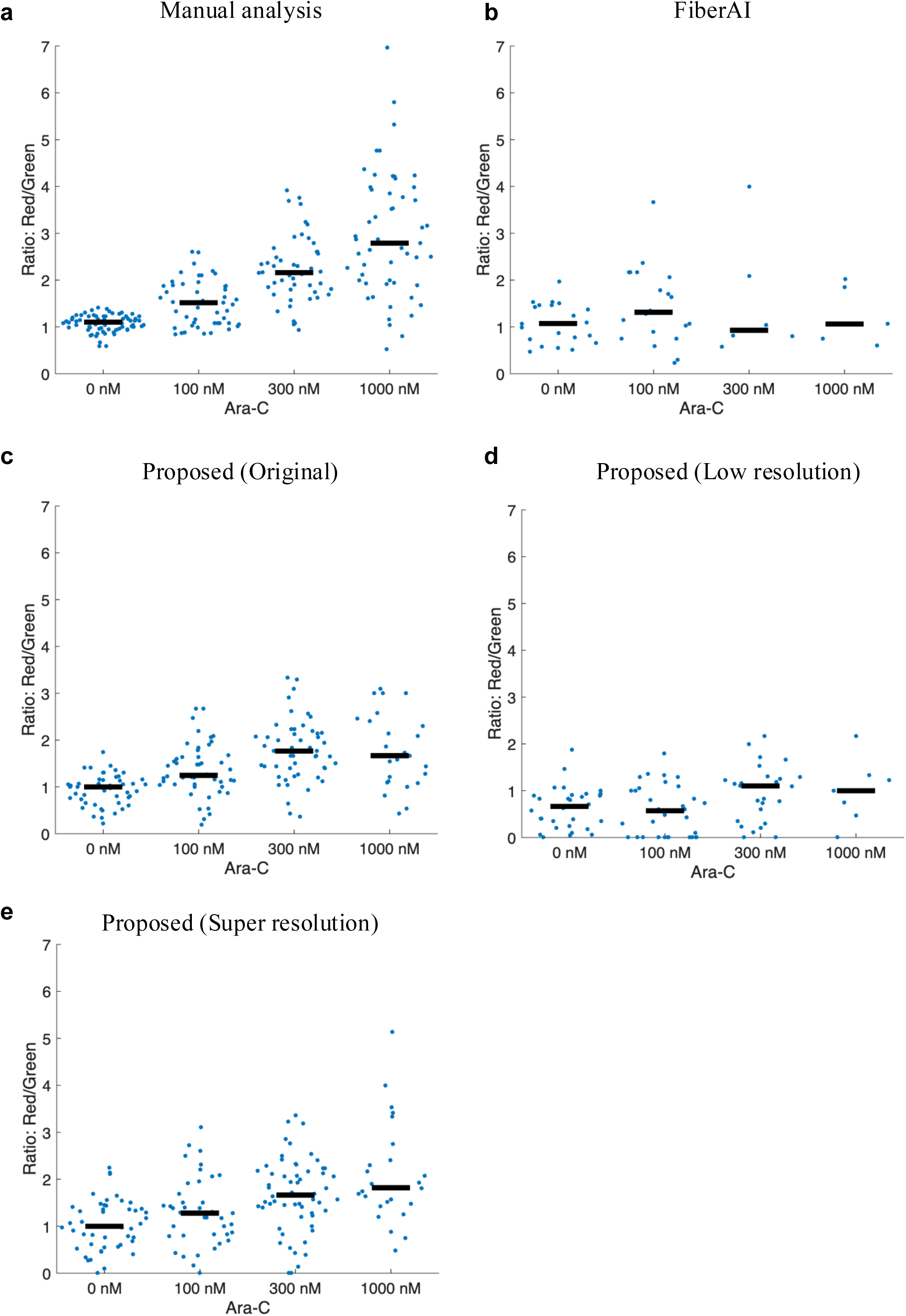
Analysis results for Dataset 2. (a) Manual analysis, (b) FiberAI, (c) Proposed system (original-resolution images), (d) Proposed system (low-resolution images), and (e) Proposed system (super-resolution images).

**Table 3.** Detection and segmentation accuracy on original-resolution images from Dataset 2.

|  |  | **Box<br>mAP 0.5** | **Box<br>mAP 0.5:0.9** | **Mask<br>mAP 0.5** | **Mask<br>mAP 0.5:0.9** |
|---|---|---|---|---|---|
| **Proposed** | **ALL** | 0.6592 | 0.5138 | 0.6558 | 0.5214 |
|  | **RG** | 0.7522 | 0.5932 | 0.7280 | 0.5811 |
|  | **RGR** | 0.5973 | 0.4601 | 0.5797 | 0.4065 |
|  | **GRG** | 0.6289 | 0.5292 | 0.6104 | 0.5080 |

### Impact of Resolution Degradation and Super-Resolution Preprocessing

A major challenge when analyzing DNA fiber images acquired across different laboratory environments is when test images have lower spatial resolution than the training dataset. Although low-resolution images passed into our YOLOv8-based model are automatically upscaled internally, the resulting blurriness can impair fiber detection. When we downsampled Dataset 2 test images from their original 960 × 720 pixels to 480 × 360 pixels using area averaging, Box mAP@0.5 and Mask mAP@0.5 dropped sharply to 0.4950 and 0.5120, respectively, and the dose-dependent effect of Ara-C was lost (Table 4 and Figure 4).

**Table 4.**
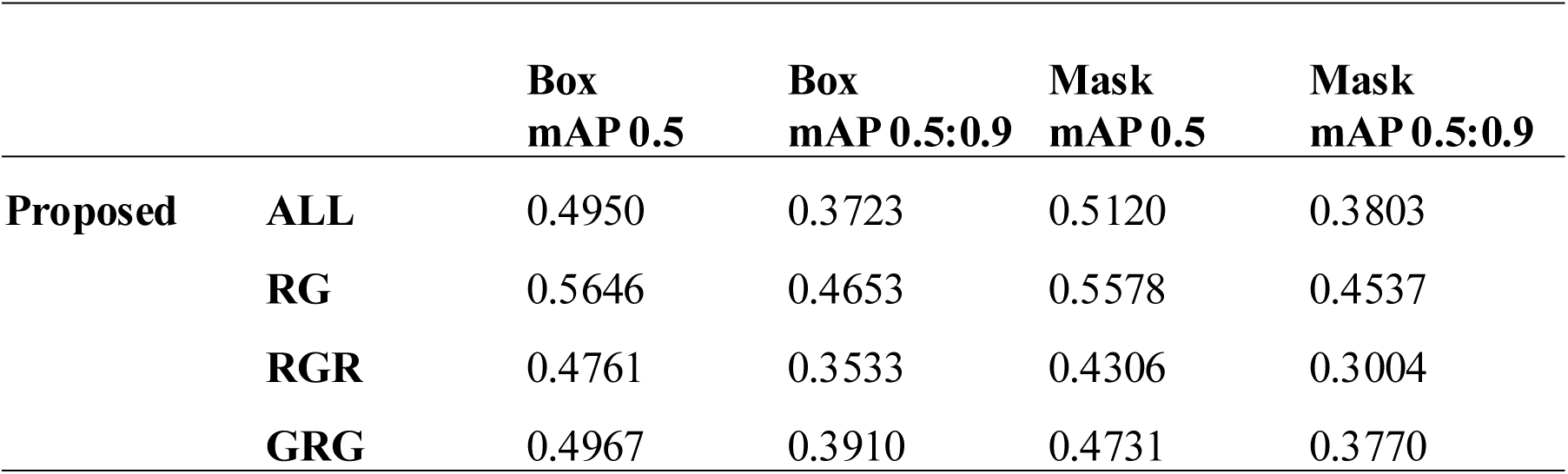
Detection and segmentation accuracy on downsampled (low-resolution) images from Dataset 2.

To mitigate this degradation, we applied Real-ESRGAN super-resolution preprocessing to the downsampled images. Consequently, Box mAP@0.5 and Mask mAP@0.5 recovered to 0.6107 and 0.6403, respectively, and the R/G ratio distribution was restored to a pattern closely matching both manual analysis and the original-resolution condition (Table 5 and Figure 4). Moreover, with super-resolution preprocessing, statistically significant differences relative to the untreated control were detected across all Ara-C concentrations (Table 6). These findings demonstrate that while low-resolution image acquisition or compression severely degrades DNA fiber analysis accuracy, our super-resolution preprocessing effectively compensates for this loss by restoring fiber structural continuity and color boundary sharpness.

**Table 5.** Detection and segmentation accuracy on downsampled images from Dataset 2 after AI super-resolution preprocessing.

|  |  | **Box<br>mAP 0.5** | **Box<br>mAP 0.5:0.9** | **Mask<br>mAP 0.5** | **Mask<br>mAP 0.5:0.9** |
|---|---|---|---|---|---|
| **Proposed** | **ALL** | 0.6107 | 0.4721 | 0.6403 | 0.4855 |
|  | **RG** | 0.7165 | 0.5720 | 0.7058 | 0.5904 |
|  | **RGR** | 0.5928 | 0.4409 | 0.5305 | 0.3792 |
|  | **GRG** | 0.6261 | 0.5039 | 0.5942 | 0.4811 |

**Table 6.** Results of Student’s *t*-test for the Dataset 2 analysis shown in Figure 4, comparing each Ara-C treatment concentration against the untreated control (0 nM). * *p* < 0.05, ** *p* < 0.01, *** *p* < 0.001, n.s.: not significant.

|  | **Image condition** | **0 nM vs 100 nM** | **0 nM vs 300 nM** | **0 nM vs 1000 nM** |
|---|---|---|---|---|
| **Manual** | **Original** | *** | *** | *** |
| **Proposed** | **Original** | n.s. | *** | *** |
|  | **Low-resolution** | n.s. | * | n.s. |
|  | **Super-resolution** | * | *** | *** |

\* p < 0.05, \*\* p < 0.01, \*\*\* p < 0.001, n.s.: not significant.
Statistical significance of differences between the control condition (0nM) and each Ara-C treatment condition (300–1000nM) evaluated by Welch’s t-test.

### Evaluation of Generalizability Across Institutions

To further evaluate cross-institutional generalizability, we tested our method on Dataset 3, which was acquired at an external institution (kindly provided by Dr. Murai at Ehime University) using human DU145 cells. In accordance with the original study’s convention, reduced replication velocity was evaluated as a decrease in the Green/Red (G/R) ratio.

Figure 5 illustrates the G/R ratio distributions obtained via manual analysis and our proposed method. In manual analysis, CPT monotherapy reduced the G/R ratio compared to the control, whereas ATR inhibitor monotherapy showed no significant difference; notably, co-treatment with CPT and an ATR inhibitor rescued the G/R ratio relative to CPT alone. Because Dataset 3 images had a resolution of 512 × 512 pixels, we applied Real-ESRGAN super-resolution preprocessing prior to analysis. Our system achieved a Box mAP@0.5 of 0.5732 and a Mask mAP@0.5 of 0.5571 (Table 7), clearly capturing both the CPT-induced reduction in the G/R ratio and its partial rescue upon ATR inhibition, closely mirroring the manual results. These outcomes confirm that our framework possesses strong generalization capability for images acquired under experimental and imaging conditions distinct from the training environment.

**Figure 5.**
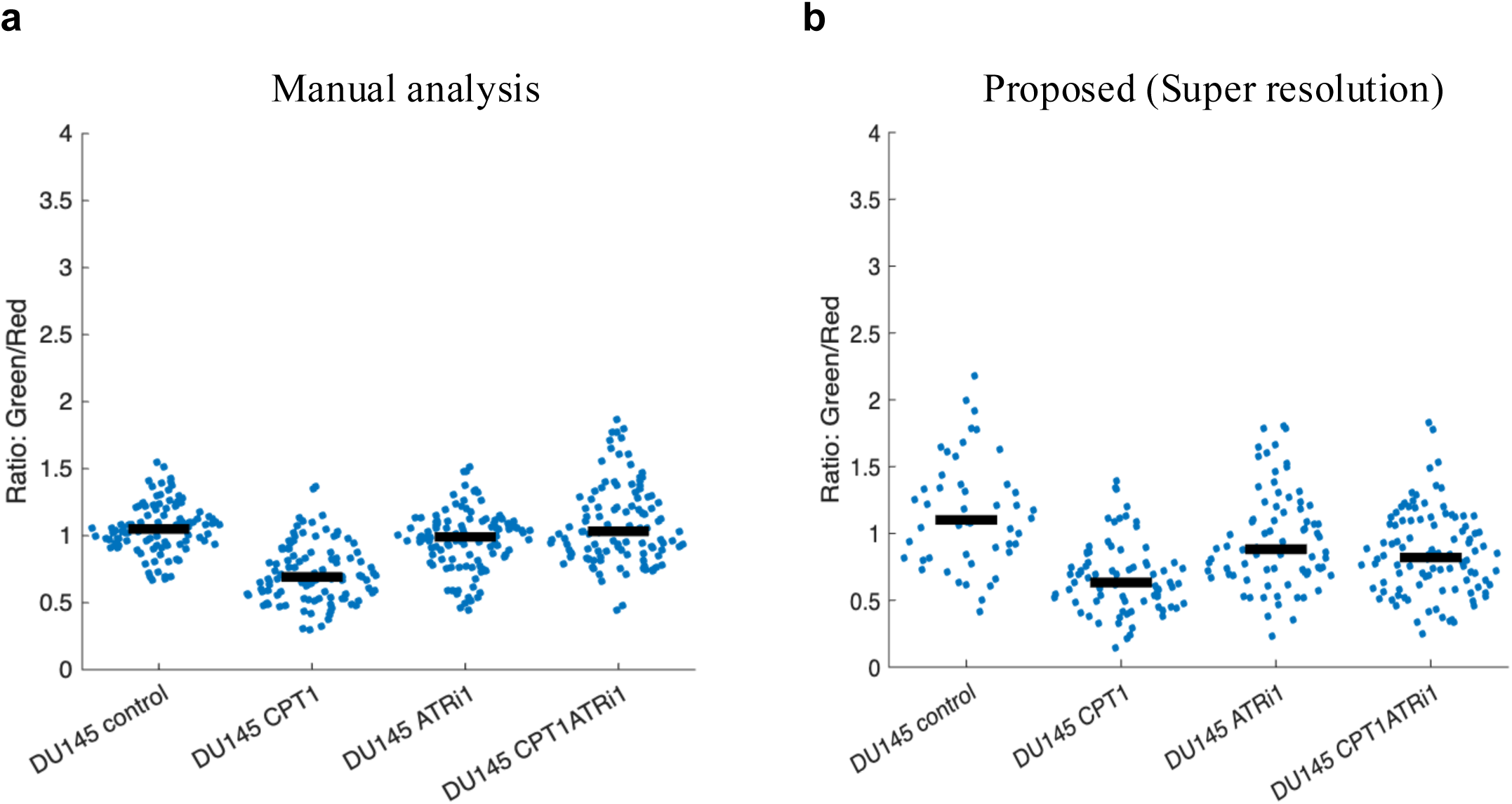
Analysis results for Dataset 3. (a) Manual analysis and (b) Proposed model (with super-resolution preprocessing).

**Table 7.** Detection and segmentation accuracy on Dataset 3 after AI super-resolution preprocessing.

|  |  | **Box<br>mAP 0.5** | **Box<br>mAP 0.5:0.9** | **Mask<br>mAP 0.5** | **Mask<br>mAP 0.5:0.9** |
|---|---|---|---|---|---|
| **Proposed** | **ALL** | 0.5732 | 0.4478 | 0.5571 | 0.4169 |
|  | **RG** | 0.7650 | 0.5834 | 0.7260 | 0.5649 |
|  | **RGR** | 0.2955 | 0.2300 | 0.2888 | 0.2226 |
|  | **GRG** | 0.6371 | 0.4958 | 0.6224 | 0.4645 |

### Implementation as a Web Application

To make the analysis system accessible for routine use by biologists, we deployed it as an intuitive web application (Figure 6a). Users simply specify two parameters—the detection confidence threshold and physical scale per pixel—and initiate analysis by dragging and dropping or selecting image files. Up to 20 images can be uploaded simultaneously to prevent excessive memory consumption, with images processed sequentially. The entire workflow runs within a standard web browser, requiring no local environment setup or command-line operations.

**Figure 6.**
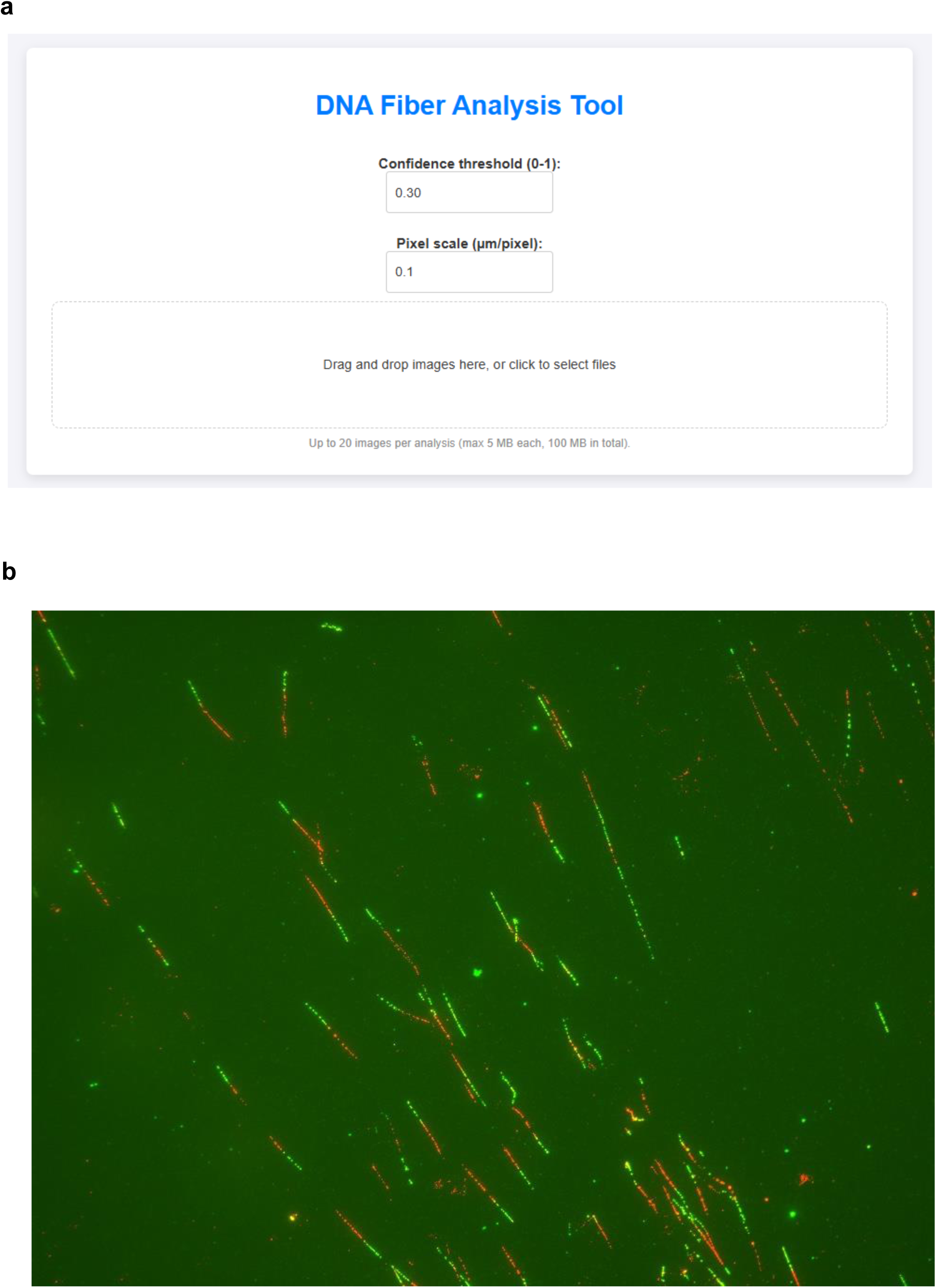
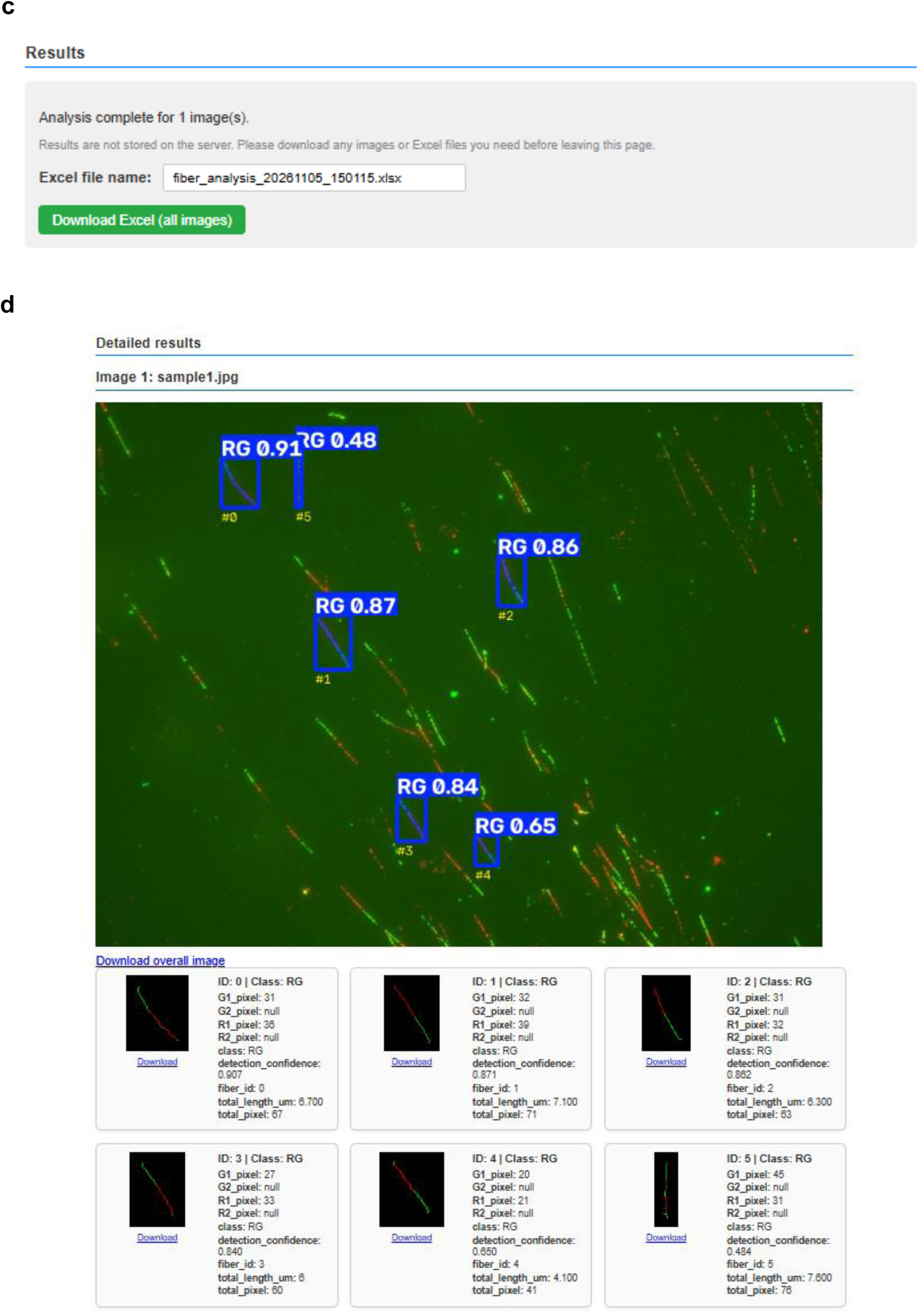
Overview of the web application interface. (a) Input and parameter configuration screen, (b) representative input DNA fiber image, (c) summary Results screen displayed upon completion of analysis, and (d) Detailed Results screen displaying overlaid bounding boxes and cropped fiber thumbnails.

The application’s behavior when analyzing the sample image shown in Figure 6b is as follows. Upon completion of inference, a download link for an Excel summary file is presented first (Figure 6c). This spreadsheet compiles the image filename, fiber ID, structural class, detection confidence score, segment-wise pixel counts, total pixel count, and physical fiber length, allowing users to review all quantitative data in a structured table and download it under a custom filename.

Below the download link, visual detection results are displayed for each image (Figure 6d). Each detected DNA fiber is annotated with an overlaid bounding box displaying its structural class, detection confidence score, and identification number. Beneath the full image, cropped bounding-box thumbnails and corresponding measurements are listed for every individual fiber. Because centerline segments are only a few pixels wide in the full-field view, these magnified thumbnails allow users to visually inspect the centerline color classification. Furthermore, matching identification numbers link each cropped thumbnail back to its exact position in the full image, enabling researchers to rapidly verify automated detection outputs.

Traditionally, DNA fiber length measurement has relied on manual tracing by researchers, incurring substantial labor and subjective variability. By seamlessly integrating image upload through quantitative export into a single browser-based workflow, this web application provides a practical platform for rapid and objective DNA fiber assay analysis.

To simplify the initial release, the AI-based super-resolution preprocessing module was omitted from the first version of the web application, which currently implements DNA fiber classification and length measurement only. We plan to integrate the super-resolution module in upcoming version updates.

## Discussion

In this study, we developed a novel YOLOv8-based automated analysis system for DNA fiber assays. While several AI-based DNA fiber analysis tools have been reported previously, our system is distinguished by two key innovations: (1) highly reliable fiber detection enabled by high-precision instance segmentation training using SAM, and (2) broad compatibility across image resolutions achieved through Real-ESRGAN super-resolution preprocessing.

Whereas the pioneering FiberAI system relies on a Mask R-CNN architecture, YOLOv8 offers substantial architectural advancements. In particular, the paradigm shift from a two-stage detector (Mask R-CNN) to a one-stage anchor-free detector (YOLOv8) plays a pivotal role. Specifically, the synergy between the Decoupled Head—which independently optimizes classification and localization—and refined bounding-box regression via CIoU and Distribution Focal Loss (DFL) substantially reduces both false negatives (missed fibers) and false positives (misdetections), even in noisy fluorescence backgrounds.

Although our system demonstrated consistent accuracy on DNA fiber images acquired under external imaging environments, existing AI-based analysis tools—including ours—are still trained primarily on datasets generated within the developers’ own laboratories, which inherently limits universal generalizability. Because our system is implemented as a web application, we plan to continuously validate its performance on diverse datasets acquired across multiple institutions. When suboptimal generalization is observed on specific imaging setups, we intend to incorporate contributed images from diverse environments into our training pipeline to iteratively upgrade the model.

Beyond basic measurements of fiber length and R/G (or G/R) ratios, DNA fiber assays are also used to assess replication fork stalling—by measuring the symmetry of bidirectional green tracts flanking a central red tract in initiation (GRG) patterns—as well as replication origin firing frequency based on inter-origin distances. While the current version of our system implements fundamental track length measurements, we plan to expand its analytical capabilities to support these advanced replication metrics in future updates.

## Data Availability

The analytical model developed in this study has been implemented as a web application and is publicly accessible at the following URL: https://nucleochromo.sd.tmu.ac.jp/.

## Acknowledgement

We thank Dr. Junko Murai (Ehime University) for providing the DNA fiber images. During the preparation of this manuscript, the authors used Gemini (Google) for English translation, and subsequently reviewed and edited the content as needed, taking full responsibility for the publication.

